# JETPAK: Saddling Mice For Untethered Large-Scale Neural Recording

**DOI:** 10.64898/2026.12.28.777179

**Authors:** Sasini Wickramatunga, Steven Sawtelle, Sam Jager, Jennifer Colonell, Rachel Gattoni, Ben Arthur, Andrea Gugiu, Peizhen Yang, Andrew Woehler, Sue Ann Koay

## Abstract

Instruments for recording brain activity in freely behaving mice are limited by what the head can carry, whether electronics, optics or the batteries that power them. We present a general solution for instead carrying loads on the torso. JETPAK (Just an Extensible Tetherless PAyload Kit) is a backpack shaped as a saddlebag, with its heavy components at the sides and an elastic strap that is adjusted to each mouse. It straps onto an awake mouse in under two minutes, and stays in place through climbing, jumping and falls. After brief acclimation, mice carried backpacks of up to 9 g while they explored, squeezed through narrow gaps and foraged in pairs. As a first payload, we built a datalogger that records the full bandwidth of a Neuropixels 2.0 probe. In hippocampal CA1, across sessions including those 90 days apart, it recorded putative place cells with fields inside tunnels, on stairs and on an upper level. JETPAK is inexpensive, open-source, and built to be extended to other payloads and species.

## 1 Introduction

Small model organisms and their wealth of experimental tools are foundational to modern neuroscience, perhaps none more so than the unassuming laboratory mouse. Mouse neuroscience owes much of its progress to head-fixed and tethered setups, which have made it routine for researchers to study how large neural populations encode information, down to the timing of individual spikes. Researchers are also increasingly studying mice on their own terms [1–3]. The laboratory mouse can master labyrinthine mazes [4], form social structures in semi-natural arenas [5], and even live in outdoor enclosures [6–8]. Recording neural populations at comparable scale and precision during such behaviors presents a much greater challenge in small animals than in larger ones such as rats [9]. Recording hundreds of channels or imaging at high temporal resolution demands substantial power and data bandwidth, with far less room for the necessary hardware on a mouse. The field has risen to this challenge in two ways: by thinning the tether that links the head to acquisition hardware [10], or by shrinking a standalone package carried on the head, whether a datalogger [8] or a microscope [11]. Yet even the thinnest tether still binds the animal to fixed equipment [12], and even the smallest head-mounted package loads a part of the body that mice did not evolve to burden.

Both tethered and packaged strategies treat the head as the only place to put hardware. Inspired by the remarkable strength of mice relative to their size, we instead offload as much as possible to the torso. Mice routinely hang upside-down, can grip and lift weights as heavy as themselves [13], and have a higher strength-to-weight ratio than rats [14]. They can also carry substantial loads when ergonomically distributed: pregnant females gain about 40% of their body weight by mid-gestation [15] and nearly double in weight near term. Strapping a rigid, bulky load such as a circuit board onto the torso of a mouse, and keeping it there, is however a challenge of its own. Mice must learn to wear a backpack without the toll of repeated anesthesia [16, 17]. The backpack must not get in the way of natural behavior, and the payload it carries should not slip or twist over time. Here we present JETPAK (Just an Extensible Tetherless PAyload Kit), a backpack that meets these challenges and can be strapped onto an awake mouse in under two minutes.

Mice readily adapted to JETPAK through a short, stepwise habituation protocol. Wearing it, they explored, climbed, and interacted with objects and with each other. Even with the heaviest backpack we tested, 9 g, mice climbed a mesh tower and pulled themselves up tall vertical surfaces. As a first payload, we built a datalogger that records the full bandwidth of a Neuropixels 2.0 probe [18, 19] for up to 45 minutes. Moving all recording electronics to the torso places JETPAK in a part of the design space that, to our knowledge, no other untethered system achieves: 384 channels with less than 2 g added to the head (Fig. 1a). This datalogger backpack weighs 7.2 g, roughly a quarter to a third of the weight of a typical adult C57BL/6 mouse (20–30 g). Recording quality matches that of tethered recordings, and holds stable over months. JETPAK thus preserves the longitudinal advantage of chronic Neuropixels implants [20–22]. To facilitate community adoption and extensions of JETPAK, we will release open-source hardware and firmware designs, CAD tools, assembly guides, behavioral protocols, and a graphical interface for acquisition and synchronization.

**Fig. 1.**
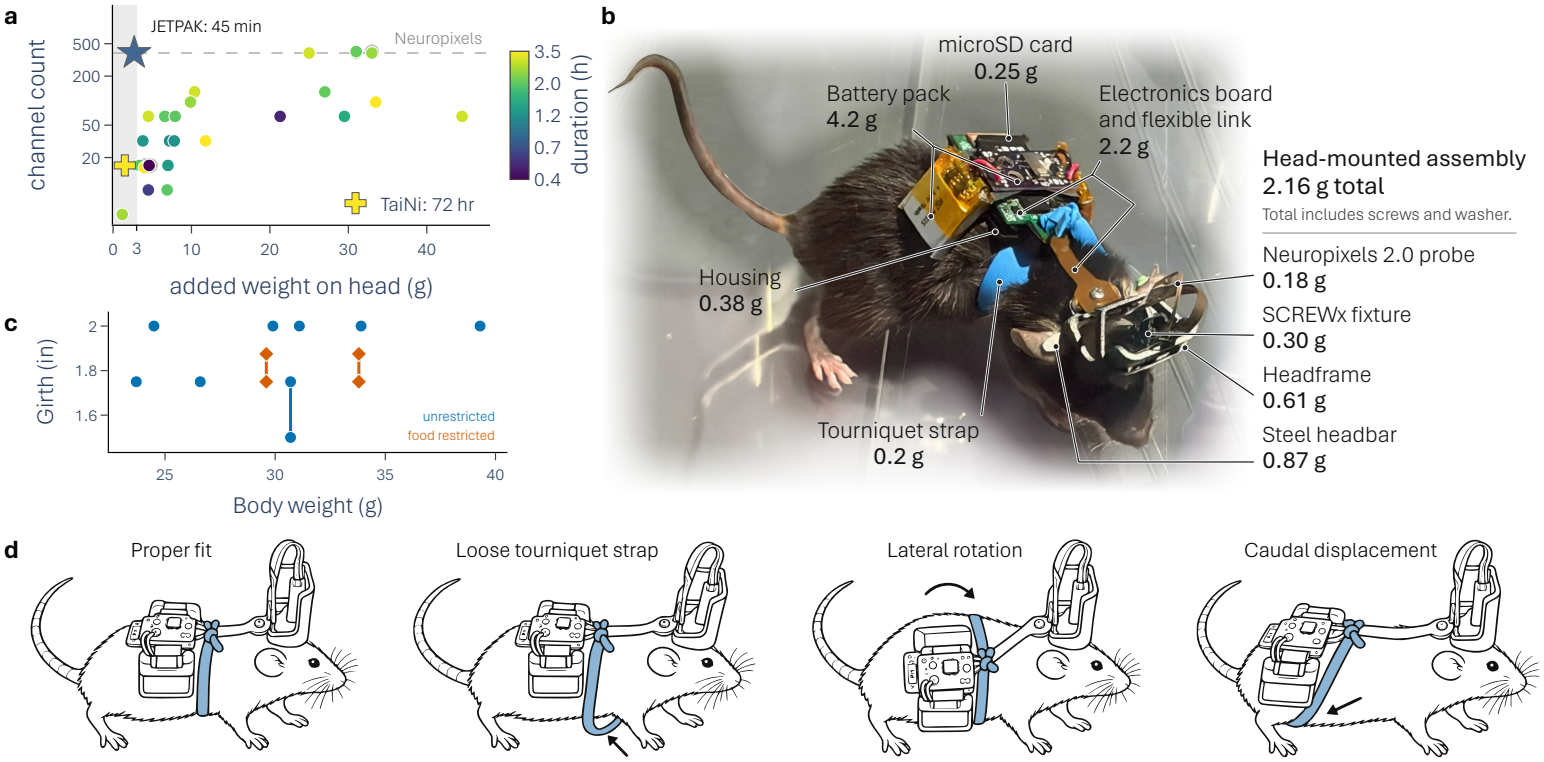
Why a backpack, and how to put one on a mouse. a, Channel count against weight added to the head for existing recording systems, colored by recording duration. Weight added excludes the probe and its fixture for all systems. For JETPAK it comprises the headbar and frame, without the removable casing used for group housing. **b,** Photo of a mouse wearing JETPAK with the recording payload: probe, flexible link, backpack and batteries, with the weight of each component. **c,** Girth of mice against their weight. Girth was measured as the length marked on the strap once tightened. Colors distinguish food-restricted mice from those with free access to food. Lines join two measurements of the same mouse in the same session, with the strap tightened first and then readjusted after a change in posture. **d,** Illustration of good versus bad fits of a backpack strapped on a mouse.

## 2 Results

House mice routinely pass through openings about 6 mm across [23], presumably helped by slippery fur, compressible soft tissue, and their ability to stretch out to narrow the trunk. The design of JETPAK solves the problem of balancing a bulky, heavy, and rigid payload on such an animal, while ensuring that the animal does not slip out. We shaped the backpack as a saddlebag (Fig. 1b). The heavy components, here two identical batteries, hang at the sides. Lighter components such as the circuit board and SD card form a bridge between them that rests on the back of the mouse. The low center of mass makes this configuration stable. Even so, the backpack must be secured to the body, for example using a strap. It would otherwise tend to slide backward, in the direction that the fur lies, and could also slip around the trunk. The strap has to satisfy two requirements. It needs enough grip to stay put during vigorous activity. It also must not irritate the mouse, or behavior will be dominated by attempts to groom or pull at the backpack. We use a tourniquet strap, which is elastic, grips well, and has the important advantage of being biocompatible. Nor is there one size to fit. The girth of mice changes with posture, and does not seem to clearly depend on their weight (Fig. 1c). JETPAK thus uses a strap routing design that allows the length to be easily adjusted to each mouse at each fitting, and secured with a simple knot (Fig. 1d).

As a first application, we engineered JETPAK to be a datalogger that records from a Neuropixels 2.0 probe. Moving data acquisition to a custom circuit board on the backpack leaves only the bare probe (0.18 g, without headstage) on the head, together with the fixtures that support and protect it. To chronically implant a probe, we used SCREWx [24], a fully 3D-printable fixture that is lightweight (0.30 g), compact, and allows the probe to later be explanted and recovered. A steel headbar (0.87 g) cemented at the posterior of the skull serves three purposes. First, it lets us head-fix the mouse to fit the backpack. Second, it is where a flexible but inelastic section of the circuit board, the link, is fastened by a screw (Fig. 1b), which mechanically decouples the probe from forces on the backpack. Third, it holds a 3D-printed frame around the implant (0.61 g; totaling 2.16 g on the head, screws and washer included). This frame shields the probe from direct contact as the mouse moves around, holds the probe cable down, and has stops that limit sideways motion of the link. The torso carries the weight of the backpack, and friction from the tourniquet strap keeps the backpack in place during movement. The link, constrained by the headbar and the frame, limits how far the backpack can be displaced. This prevents both the gradual accumulation of small movements and occasional large slips.

### 2.1 Mice climb, jump and forage together while wearing a backpack

Acclimation is a critical part of the JETPAK design. It keeps the device from becoming aversive, and makes it an unremarkable part of the routine instead. A practiced mouse will then begin to explore its surroundings and interact with objects as soon as the backpack is on, instead of freezing or grooming at the backpack. To assess how quickly and how well mice can adapt, we used mock backpacks that had the same components and layout as the Neuropixels 2.0 datalogger, except that the weight of their mock batteries was varied to produce backpacks of 5 g to 9 g. The mice carried the same head implant as for recordings, with a broken or dummy probe in place of a working one. We introduced JETPAK in steps and without anesthesia: head fixation, touch of the strap, a lighter backpack and then a heavier one, at a pace set by the response of each animal (Methods).

Mice were then put in an arena with multi-level tunnels and scattered food (Fig. 2a). For reference, the first and last sessions were without a backpack; mice wore JETPAK in every session in between (Fig. 2b). Across 52 human-scored sessions with JETPAK, we heard no vocalizations, and mice explored and ate or drank in all sessions. Markerless pose tracking shows that mice quickly regained fluency in exploration and climbing. They not only took the stairs but also pulled themselves up onto tunnels 8.3 cm tall by their forepaws, and jumped down from the upper levels (Fig. 2c). Mice moved for less of each session with a backpack than without (Fig. 2d). When they did move, however, their speeds were similar in both conditions (Fig. 2e), and their paths were similarly winding (Fig. 2f). Moving speed declined gradually across sessions, and was very similar in the last two sessions, with and without JETPAK. We attribute this decline to the arena becoming familiar and to more time spent finding and eating food, and not to the backpack.

**Fig. 2.**
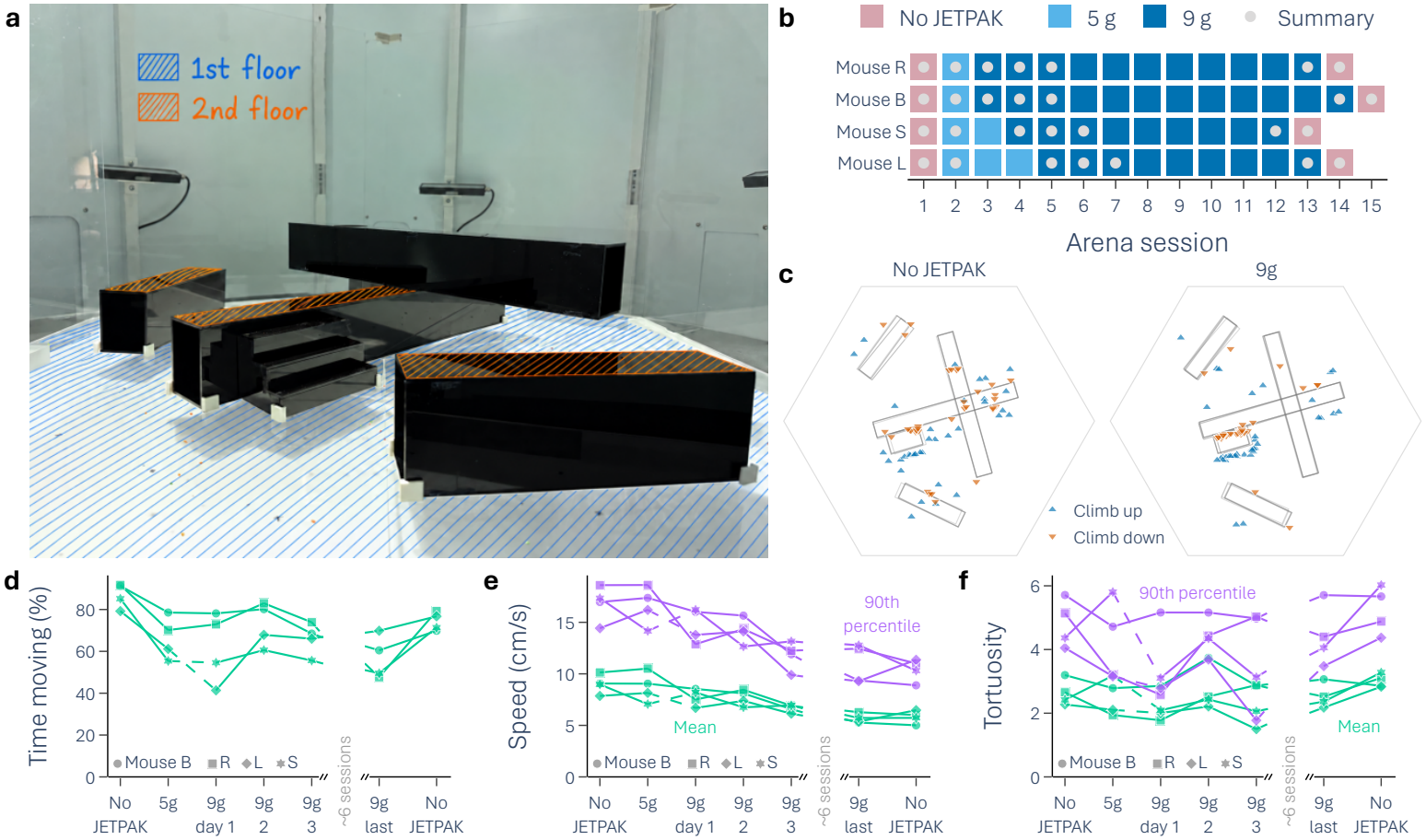
Mice acclimate readily to moving around with a backpack. a, Perspective photo of the arena with multi-level tunnels. The tunnels are made of IR-transparent acrylic. **b,** Load carried by each mouse on each day of acclimation. **c,** Climbing locations in the tunnel arena, on days with no and with a 9 g JETPAK. Data from all mice included, but for a subset of days as marked in (b). Climb up (down) locations are defined as where the height of the rump crosses 10% (90%) of the full range of a climb. **d,** Fraction of time spent moving, **e,** mean and 90th percentile speed when moving, and **f,** tortuosity when moving, against days of acclimation, with and without JETPAK. The days shown are marked in (b).

A post-surgical protocol paired with a protective implant cover allowed mice to be rehoused with cagemates over months without any visible implant damage (*n* = 7 mice, Methods). We put two mice together in a cluttered playground, both wearing backpacks and with the protective cover removed (Fig. 3a). Pair 1 were not cagemates, pair 2 were. Mice did not chew each other’s backpacks or the exposed implants. They explored the playground and interacted with objects, with little of the circling along the outer walls known as thigmotaxis. Compared to a later session in which they did not wear JETPAK, mice spent more time walking in the open space and less time on or close to objects (Fig. 3b). This difference could also reflect learning how to interact with the objects, since the session without JETPAK came later. The two mice were usually at different objects, or one was at an object while the other was in the open space (Fig. 3c). In both conditions, mice made their way between the tall acrylic rods of a “forest” where food had been scattered, squeezing through gaps not much wider than the backpack.

**Fig. 3.**
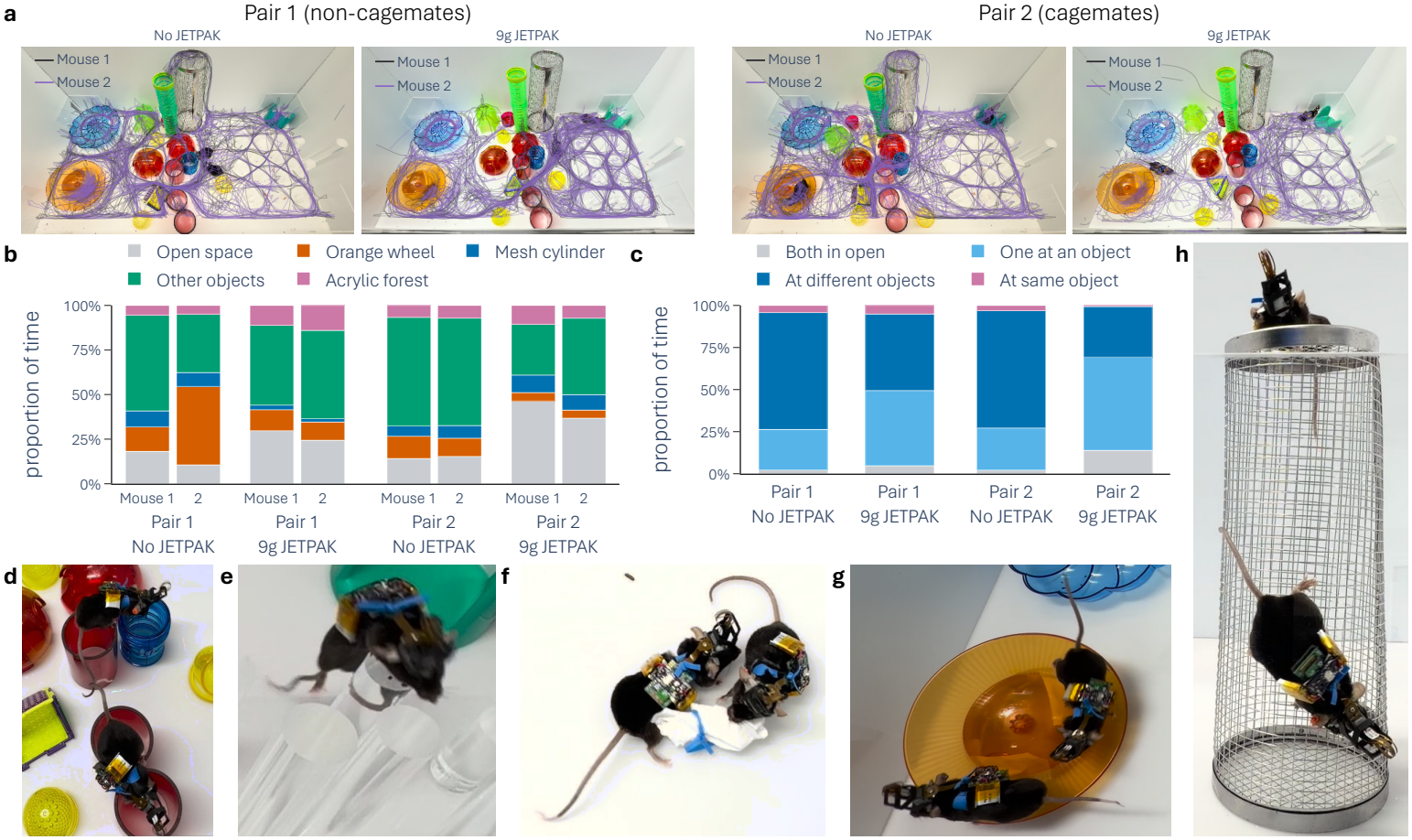
Mice exhibit rich behaviors while wearing a backpack. a, Trajectories of two pairs of mice in a cluttered playground, a pair of non-cagemates (left) and a pair of cagemates (right). **b,** Proportion of time mice spend on different activities in a cluttered playground, with and without wearing JETPAK. **c,** Proportion of time mice spend being at the same or different objects, with and without wearing JETPAK. **d,** Mice crossing the barrier of objects by walking along rims. **e,** Mouse catching hold of an acrylic rod after pushing off the ground. **f,** Mouse carrying a pouch of food. **g,** Two mice on the running wheel at the same time. **h,** Mice on top of the mesh tower and climbing down it.

Mice made a wide range of movements in the playground despite the added weight and bulk of JETPAK. The cluttered space and food scattered throughout it encouraged movements that called for strength, balance and coordination (Supplementary Videos). Mice found several ways to cross the barrier of tightly packed objects that divided the playground into two halves. They pushed objects aside to open up passages, took openings made by the other mouse, and climbed over the barrier, at times walking together along the thin rims of objects (Fig. 3d). Some of the food was on top of the rods that made up the acrylic forest. One mouse began checking the tops of the rods, and the other soon did the same. Mice went from one rod to the next, rearing against them and eating from the shorter rods while standing on their hind legs. They pushed off their hind legs to catch hold of rods as tall as 15 cm with their forepaws, dislodging the food onto the ground as they fell back (Fig. 3e). Mice chased one another for larger pieces of food, and could carry a pouch with food in it (Fig. 3f). Two mice could balance on the same moving wheel at once (Fig. 3g), and they readily scaled a mesh tower (Fig. 3h). Across sessions in both the playground and the tunnel arena, including repeated grooming, jumps, climbs and falls, we observed no appreciable displacement of the backpacks.

### 2.2 A payload that records from Neuropixels 2.0

Recording all 384 channels of a Neuropixels 2.0 probe at 30 kHz, without compression, produces a data rate of 1.08 GB min*^−^*^1^. Transmitting this stream wirelessly would draw over 250 mA, against about 60 mA for writing to an SD card, favoring a data-logger design (Fig. 4a). A field-programmable gate array (FPGA) reformats the probe output for a microcontroller, which writes to a microSD card through its own SD controller (Fig. 4b). We write to the card through a microcontroller because SD interfaces implemented in an FPGA rely on licensed designs, which would have prevented an open release. SD cards pause briefly while writing, so a memory buffer holds about 40 ms of data to cover these pauses. The board draws about 200 mA while recording. Two 70 mAh batteries connected in parallel give up to 45 minutes of recording, and larger batteries would extend this for mice that can carry them. The circuit board does not rest on the mouse. A 3D-printed spacer holds it off the back, leaves an air gap, and carries a heat shield. The temperature measured at the animal-facing surface of the assembly was around body temperature of a mouse, and it was never hot to the touch when felt immediately after recording.

**Fig. 4.**
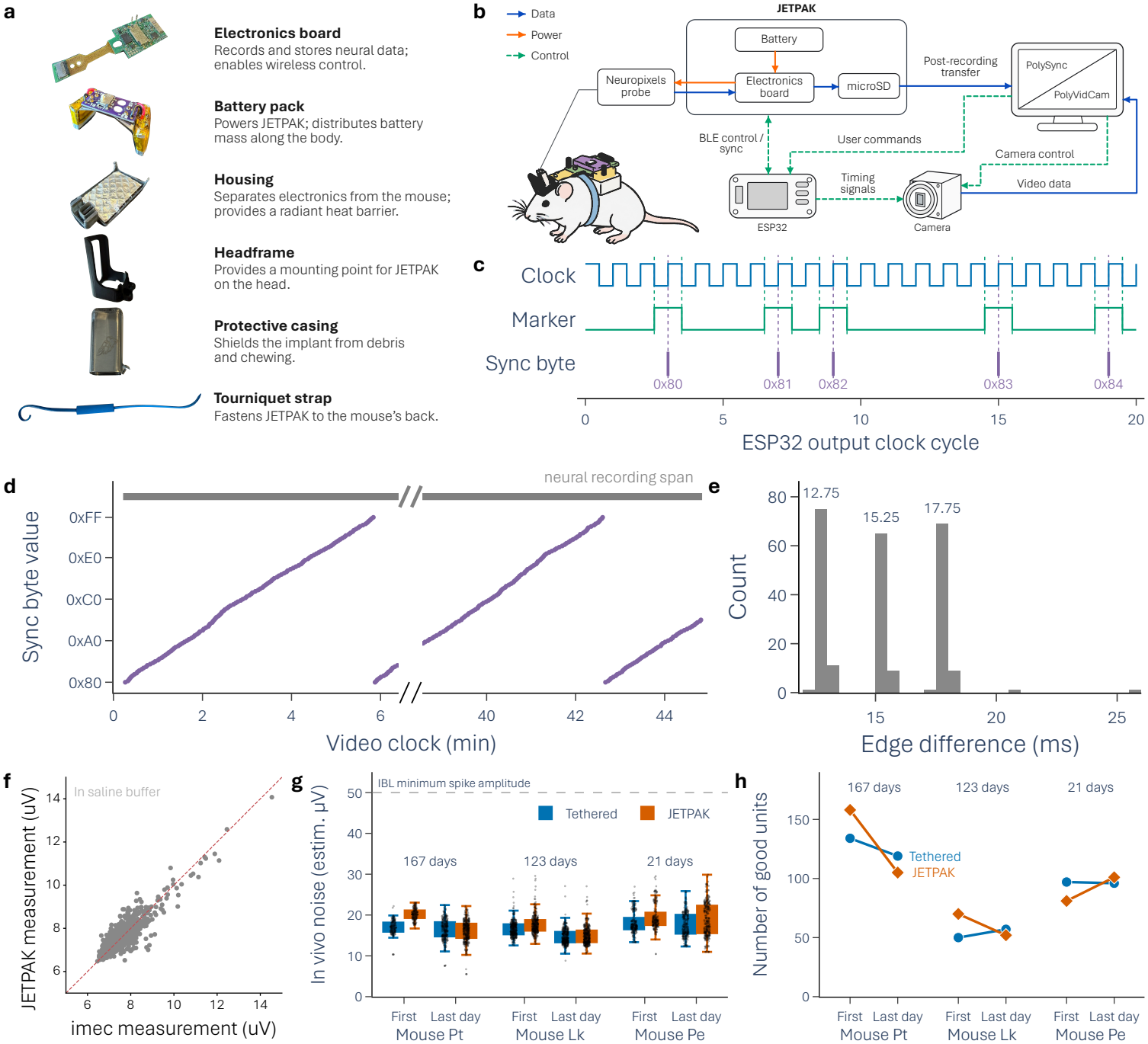
A payload that records from Neuropixels 2.0. a, Photograph of JETPAK components, with names and functions. **b,** Data and power paths from the probe to the computer. **c,** Illustration of the clock signal and synchronization markers that the ESP32 generates when running the PolySync firmware. **d,** Synchronization markers reconstructed from an actual JETPAK recording, against video frame time. **e,** Delay between a synchronization pulse and the arrival of its BLE marker in the JETPAK recording, measured with the pulse applied to saline. **f,** Noise in saline for each readout channel of three probes, recorded with JETPAK on battery against a standard imec system. Channels differ in noise because each has its own amplifier, so equal performance of the two systems should place the points along the diagonal. Noise is the power integrated from 300 to 10,000 Hz [34]. **g,** Noise *in vivo* in JETPAK sessions and in tethered recordings made before and after on the same day. Noise was estimated on quiet channels, which have little spiking activity, as 1.4826 times the median absolute deviation of the signal. The dashed line marks the smallest median spike amplitude that the IBL accepts for a good unit. **h,** Number of units that meet the IBL/RIGOR criteria [25] in JETPAK and tethered recordings, over weeks after implantation.

JETPAK is controlled over Bluetooth Low Energy (BLE), which carries commands but not neural data (Fig. 4b). We provide a firmware and software package, PolySync, which runs on an inexpensive, off-the-shelf ESP32 board (Adafruit; see Methods) and relays commands from a computer to JETPAK. Its graphical interface guides the user through probe configuration, readiness checks, starting and stopping a recording, and verified copying of the data from the SD card. During a recording, JETPAK writes two further signals into otherwise unused bits of the probe stream. One is the output of a 9-axis inertial measurement unit (IMU) on the backpack. The other is every byte that it receives over BLE, except for a stop character that can be used to end the recording before its preset duration. A converter, NP2SGLX, translates the raw recording into SpikeGLX-compatible data and metadata files, for use with standard analysis pipelines. It also serves as a data validation tool. It reports any discontinuity in the recording and where in time it occurred, and exports the IMU data and the bytes received over BLE as spreadsheets for convenience.

More broadly, PolySync is a general-purpose timing source for experiments, with or without JETPAK. The user can configure the ESP32 to generate a clock signal that can drive any data acquisition device, such as a video camera. For alignment with the independently clocked JETPAK data, the ESP32 also generates a quasi-random sequence of markers timed to cycles of its clock (Fig. 4c). Each marker is sent out as a digital pulse and, through BLE, as a numbered byte that JETPAK writes into its data stream. For example, we aligned video frames to neural recordings by having a camera record the pulses while JETPAK recorded the bytes (Fig. 4d; Methods). To measure the latency between a video frame and the arrival of its marker in the neural recording, we had the same PolySync event send a byte and trigger a voltage pulse in saline, so that JETPAK recorded both on one clock. The byte almost always arrived after one of three delays between 12 and 18 ms, spaced 2.5 ms apart (Fig. 4e). This spacing follows from markers on the 50 Hz frame clock waiting for Bluetooth transmissions at fixed 7.5 ms intervals. Neural data and video aligned by these markers are therefore offset by less than one video frame.

We verified that JETPAK records the same data as the official imec acquisition system. When a splitter board was used to send the output of one probe to both systems at the same time, the two recordings were identical, sample for sample (Methods). This test leaves one difference untested. A tethered animal is grounded through the recording system, whereas an animal wearing JETPAK is not. We therefore compared noise in saline for three probes, recorded once with the imec system and once with JETPAK on battery and no ground connection (Methods). Noise on each channel matched between the two (Fig. 4f and Extended Data Fig. 1), so the missing ground connection adds no measurable noise. Noise *in vivo* likewise did not differ appreciably between JETPAK sessions and tethered recordings made before and after on the same day, which we demonstrate longitudinally (*n* = 3 mice, see Methods). In both, the noise estimated on low-activity channels was well below the spike amplitude that the International Brain Laboratory (IBL) requires of a good unit (Fig. 4g). The median across channels was also well below the level at which the IBL recommends excluding a recording [25]. The number of good units (IBL/RIGOR criteria, see Methods) was also similar between the two, and remained stable for weeks to months after implantation (Fig. 4h).

### 2.3 Spatially consistent activity at hippocampal CA1 coordinates, months apart

Place cells are an established result in open arenas, and we asked whether JETPAK would also find them in tunnels, where tethers cannot follow. We implanted mice with Neuropixels 2.0 probes targeting hippocampal CA1, and recorded with JETPAK as they explored and climbed in the multi-level tunnel arena. Here we show data for the mouse with the longest interval between recording sessions, 90 days. By the second session, the mouse had carried its implant for five months while housed in a group, with the protective cover. Ripple-band power peaked at the same depth on the probe in both sessions, marking the pyramidal layer of CA1 (Fig. 5a). Theta prominence, a measure of rhythm strength over background (Methods), was higher when the mouse was moving or climbing than when it was stationary, as expected in hippocampus (Fig. 5b). In a session between the two, pose tracking identified one very short climbing bout, which turned out to be the mouse falling down the stairs (Fig. 5c). The IMU traces show JETPAK turning with the body through the fall and as the mouse righted itself. Neither the raw signal nor the spiking of units shows an artifact common across channels.

**Fig. 5.**
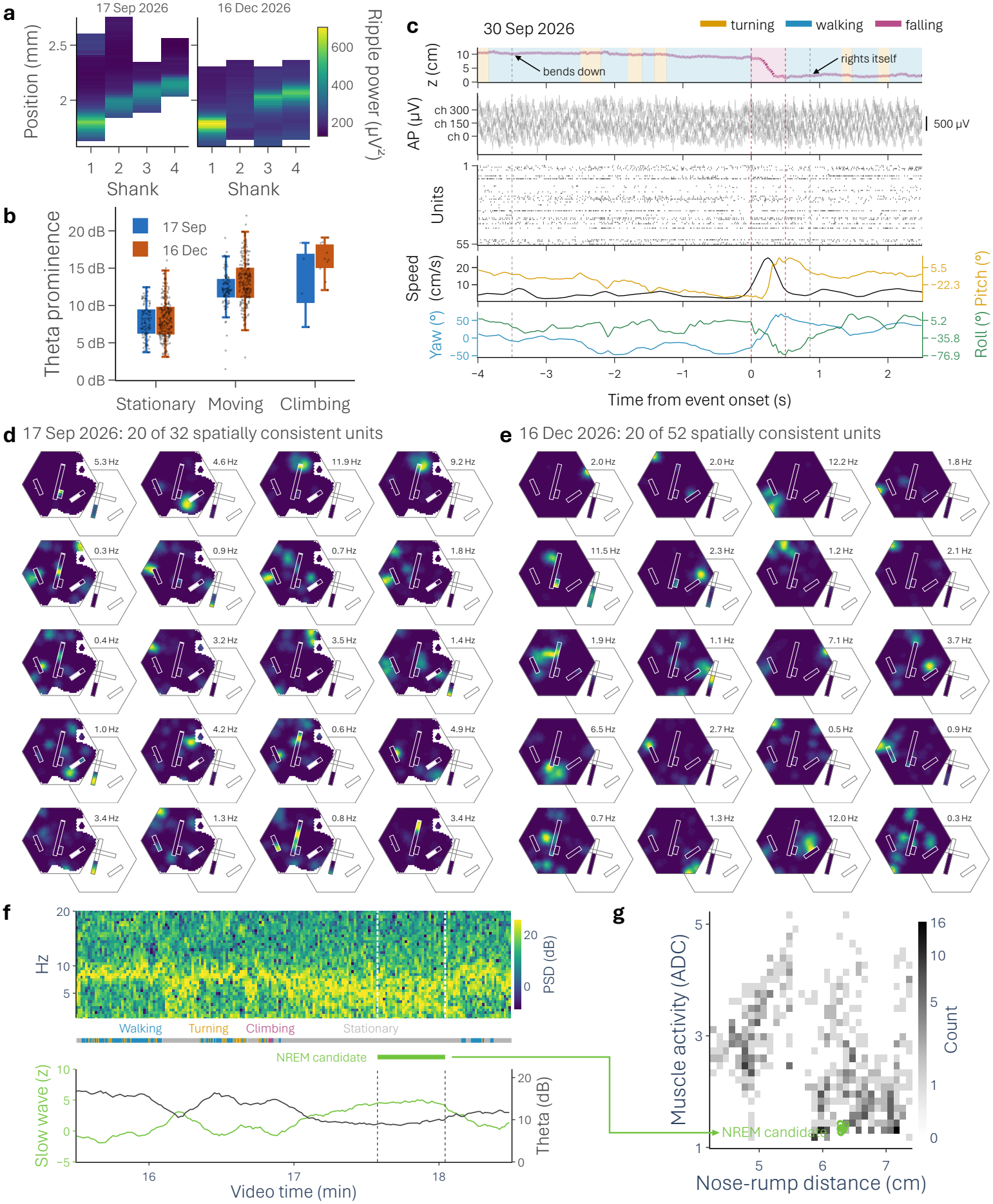
Neural recordings during behavior and sleep. a, Ripple band power by position on the Neuropixels 2.0 shanks, for two sessions 90 days apart. Position is relative to the first recording site near the tip of the probe. **b,** Theta prominence, a measure of how strongly theta frequency activity stands out above background, calculated separately for each instance of a given behavioral mode (points). **c,** Raw electrical activity traces, good units, pose and IMU data as a mouse walks and turns, including an instance of falling down the stairs. Legend continues on the next page. **d,e,** Putative place cells in two sessions, 90 days apart. Units are sorted in decreasing order of spatial information, and the top units are shown. **f,** Example transition from movement to putative NREM, showing the LFP spectrogram, behavioral states, candidate interval, and slow-wave z score (of the aperiodic exponent) overlaid with theta prominence. **g,** Estimated muscle activity (EMG proxy) versus distance from the rump to the nose along the surface that the mouse was on. The heatmap shows the distribution of observations across windows with no overlap with any putative NREM candidate; green circles mark observations from the interval in (f). Observations use overlapping 4-s windows advanced by 1 s.

To assess spatial tuning, we computed firing rate maps for the single, somatic units that had significantly higher spatial information than randomly time-shifted data (Methods). Putative place cells were present in every session, with fields in the places that the mouse visited, including inside and outside the tunnels, on the stairs, and on the second floor. Examples are shown for the first (30-minute) and last (45-minute) sessions in the tunnel arena (Fig. 5d,e). Many had more than one field, as expected in a large environment [26]. Toward the end of longer sessions, the mouse also seemed to fall asleep while wearing JETPAK. We identified candidate periods of NREM sleep as times when the background spectrum of the local field potential steepened, meaning that power shifted toward low frequencies (Fig. 5f; Methods). In these periods, an EMG signal estimated from the recording was low, in contrast to the higher values when the mouse was seen chewing on video ((Fig. 5g). Pose tracking also indicated that the mouse was stretched out, the posture that we had judged by eye to be sleep.

## 3 Discussion

Untethered recording in mice is developing quickly. Recent packages record electrophysiology [8] and cortex-wide imaging [11] from mice in groups, in large arenas and outdoors. Each does so by making the package small enough for the head. We took a different approach by solving a more general problem: how to let a mouse carry more. Our backpack solution serves any payload within its weight and size budget. Moving the load to the body has costs, but we show that they can be overcome. Mice behaved freely while carrying backpacks weighing up to 9 g, more than enough for a datalogger that records full bandwidth from a Neuropixels 2.0 probe.

As its name says, JETPAK is built to be extended, by other laboratories and for other species. Its batteries, payload and attachment can each be changed independently (Fig. 6). With a far more lenient weight and size budget than the head, a backpack could carry additional sensors, or record instead from a head-mounted microscope [11, 27] or an optical fiber. Its batteries could even be replaced by a two-wire power cable, trading some freedom of movement for much less bulk and weight. That cable needs only a basic passive commutator, not the specialized ones required for high-speed data transmission [10]. In the course of an experiment, one backpack is easily swapped for another that performs different measurements. To extend recording time, the battery pack and SD card can also be replaced without removing the backpack. A future extension would be to hold the battery pack with magnets in place of pins, making the swap easier still.

**Fig. 6.**
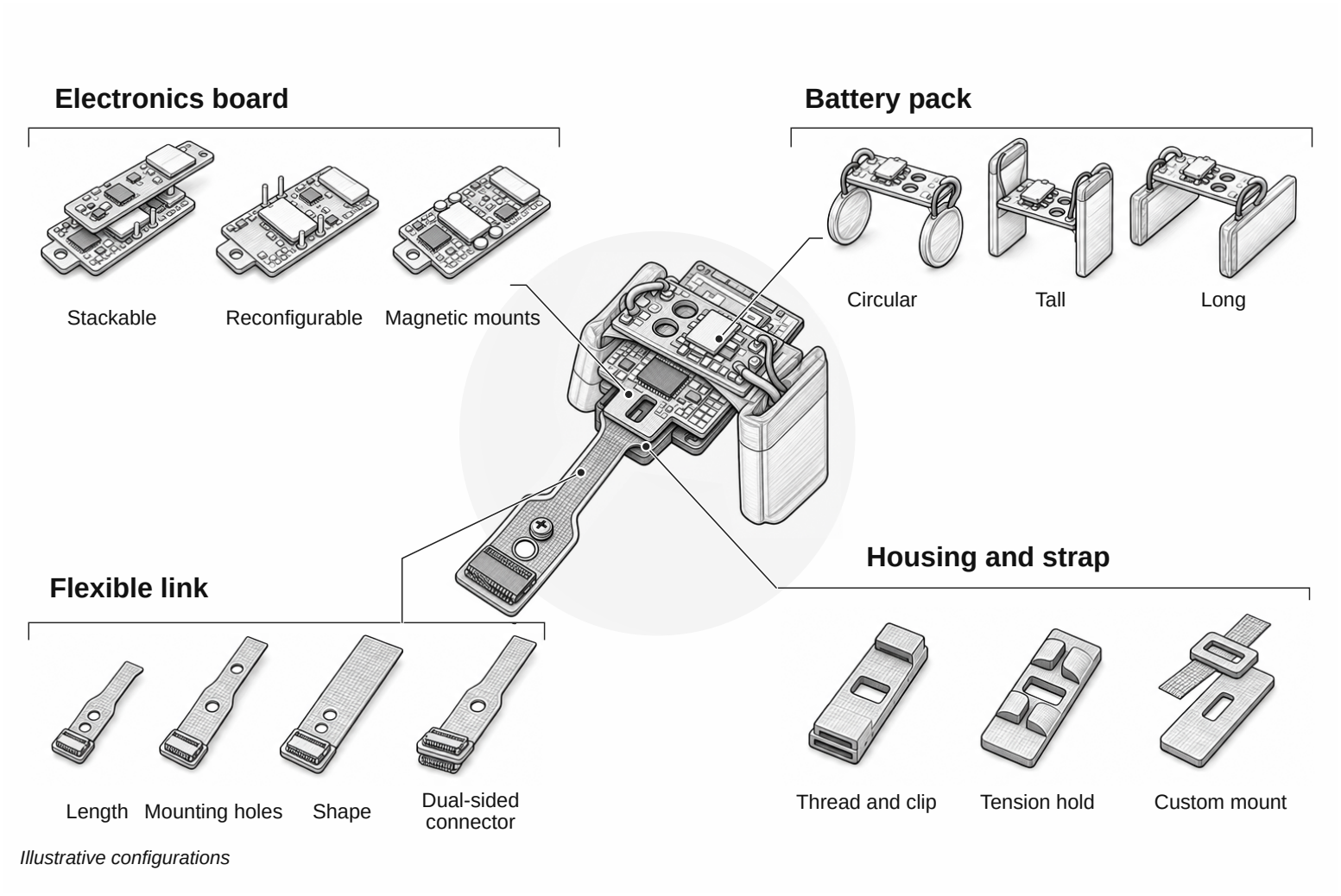
Parts of JETPAK that can be changed independently. Illustration of how JETPAK components can be varied. The electronics board, battery pack, flexible link, and housing and strap are each shown in a few alternative forms, around the assembled backpack. We have built and tried all of these except the magnetic mounts and dual-sided connector. The sketches were generated with ChatGPT Sol 6.2.

As the electronics, batteries and mounting of JETPAK are separate parts, they can be put together in different ways to meet different constraints. In rats and large bats, the electronics board and a battery pack, less than 7 g together, could be mounted on the head with no backpack. Where a more compact package is needed, as for flying animals, the batteries could be soldered directly to the electronics board. The board and batteries would then be charged as a single unit.

A natural extension of the JETPAK Neuropixels datalogger is real-time readout of neural activity. The full data stream is too large to transmit wirelessly, but the microcontroller could select a subset of channels, downsample and filter them, and send the result to a workstation over the existing BLE link. Such a stream is sufficient for online detection of hippocampal sharp-wave ripples [28–30]. It would let the experimenter monitor signal quality during a session. It would also let the workstation detect more complex activity patterns, as in real-time decoding of hippocampal population activity [31, 32], and use them to change the experiment [33]. We expect the latency of such a loop to be tens of milliseconds, set largely by the wireless link. This suits manipulations that follow a neural event more than those that must act within it.

We have designed JETPAK to be inexpensive and easy for a non-specialist to build. Its circuit boards are the one complicated part, but they can be ordered from commercial fabrication and assembly services. Preliminary quotes are under $200 per board in a batch of ten. Its other parts are off-the-shelf consumer electronics, or can be printed on a consumer-grade 3D printer. To facilitate hacking, we will release open-source hardware and firmware designs, CAD tools, assembly guides, behavioral protocols, and a graphical interface for managing acquisition and synchronization. For developers, we will also provide instructions for assembling a separate programming board. The JETPAK board attaches to it through temporary wired connections, which simplifies programming of the microcontroller, FPGA and BLE module. The space of behaviors that can illuminate brain function is vast, and we look forward to others building experiments we have not even imagined.

## 4 Methods

### 4.1 Device and software architecture

#### Hardware

The circuit board sits in the backpack, with a flexible extension that reaches the probe and leaves the head free to turn. Its processor circuit follows the open Teensy 4.1 design, built around an NXP i.MX RT1062 microcontroller. A Lattice iCE40LP1K FPGA reformats the probe output for the microcontroller, which writes the uncompressed data to a removable microSD card. The probe continues to send data even when the card pauses briefly between writes, and a memory buffer of 723 kB holds about 40 ms of data during these pauses. A card was accepted only if peak buffer use stayed below 500 kB across repeated recordings and it sustained writes of at least 20 MB s*^−^*^1^. All recordings reported here used a 64 GB V90 card (Delkin Devices), which holds about an hour of data. The board also carries a BLE module (FDK HY0021) and a nine-axis inertial measurement unit (IMU; CEVA BNO086), which reports orientation and linear acceleration at 100 Hz. A separate battery board connects the two cells in parallel through a slide switch and plugs onto pins on the electronics board. Boards were fabricated by PCBWay and assembled in house. Schematics of both boards are in Extended Data Figs. 2 and 3.

#### Power, housing, and head attachment

Battery capacity limited recordings to 45 min at an average current of about 200 mA. A flexible frame holds the two 70 mAh lithium-polymer cells, one along each flank. We could exchange packs between sessions. A strap holds the backpack against the upper torso. A 3D-printed housing separates the board from the mouse’s back. Aluminum foil acts as a radiant heat barrier.

A stainless-steel headbar allows head fixation and is where the link of the backpack is fastened. A 3D-printed headframe, also screwed onto the headbar, shields the probe fixture. Two sizes of headframe accommodate different amounts of dental cement. Between sessions, a stainless-steel casing screws onto the headframe to protect the implant from bedding and cagemates.

#### Control and data conversion

JETPAK receives commands and synchronization markers over Bluetooth Low Energy (BLE) from PolySync, which runs on an Adafruit Feather ESP32-S3 Reverse TFT board connected to the computer over USB. JETPAK stores the IMU readings and the bytes received over BLE within the neural data stream, and encodes a frame count in otherwise unused bits of the stream. The PolySync desktop application verifies each copy by comparing its SHA-256 hash with that of the original recording. NP2SGLX converts the recording to SpikeGLX-compatible files [35], checks the frame counter for gaps and exports the IMU readings and synchronization markers separately.

#### Synchronization

The cameras and JETPAK keep time independently. To relate the two clocks, we used PolySync to generate a 50 Hz camera clock and schedule markers at intervals of 0.4–2 s. Each event produces a pulse timed to the camera clock and a numbered BLE message for JETPAK. The numbers run from 128 to 255 and then wrap, and help identify missed messages. We used the shortest available BLE connection interval, 7.5 ms. For each recording, the marker pulses stored with the video frames were matched to the numbered bytes in the neural recording. The time of a byte was the neural sample at which it began to arrive. The two clocks were related by fitting a linear function, *t*_video_ = *a n*_neural_ + *b*, where *n*_neural_ is the neural sample index, *a* accounts for the difference in clock rate and *b* for the difference in start time. Candidate values of *a* and *b* were tested, with *a* limited to at most 1 s of drift over the recording. For each candidate, every marker was paired with the nearest byte within 20 ms, one to one, and the fit was refined by least squares until no pairing changed, limited to at most 20 iterations. The solution with the largest number of matched markers was kept, with the byte numbers and the timing residuals deciding between candidates that tied. Because a constant delay is absorbed by *b*, we measured the absolute delay separately (Section 4.2).

### 4.2 Bench validation

#### Data fidelity

To compare the two recording systems sample by sample, we used a splitter board to send the output of a single probe to JETPAK and to a standard imec system (PXIe or OneBox) running SpikeGLX. For this test, JETPAK used the clock of the imec headstage in place of its own, and did not write its synchronization markers, frame count or IMU data into the probe stream, so that the two recordings could be compared directly after conversion. The test signal was a 1 kHz, 3 mV sine wave in saline, as in the gain test of the Neuropixels 2.0 manual [36], with an amplitude chosen to cover a large part of the amplifier range. The recordings were aligned in time to account for their different start times, and the overlapping samples, spanning more than 8 min, were compared. The two systems differ only in how they convert probe values to signed integers at negative saturation, where the imec system limits values to *−*2047 whereas our converter allows *−*2048 to follow the standard for 12-bit numbers. Otherwise, the output from the JETPAK and imec recording systems are bit-for-bit equivalent.

#### Noise in saline

In tethered recordings, the animal is grounded through the probe ground to the recording system, which keeps its potential within the range of the amplifiers and can reduce noise. An animal wearing JETPAK has no such connection. The splitter test does not cover this difference, because there the saline is grounded through the imec system. To measure the noise floor for untethered recordings, we recorded from the same three probes in saline with each system, following the self-referenced noise test of the Neuropixels 2.0 manual [36], with JETPAK on battery and the saline not connected to ground. The reference and ground connections on the probe flex were joined, as in the animal experiments. The lowest 3 mm or so of the probe was immersed in phosphate-buffered saline, with the reference connected to a platinum counter electrode. Recordings with the imec system lasted 2 min, after about 3 min for the amplifiers to warm up. Recordings with JETPAK lasted 10 min on freshly charged batteries and were analyzed from 300 s onward, for the same reason. Each probe was recorded once with each system. Noise power was integrated between 300 and 10,000 Hz for each channel [34]. Noise varies between channels and is strongly correlated between the two systems, so measurements were compared channel by channel (Fig. 4f and Extended Data Fig. 1). Two one-sided tests (TOST) with 95% one-sided confidence showed that the mean difference between systems was no larger than 0.02 *µ*V.

#### Marker delay

To measure absolute delay, we used a PolySync event to trigger a square pulse in saline. The pulse and the corresponding BLE marker appeared in the same file, allowing us to compare their times directly (242 markers). The measured delay was 12 to 18 ms (Fig. 4e).

### 4.3 Animals

#### Subjects and housing

The Institutional Animal Care and Use Committee of the Howard Hughes Medical Institute Janelia Research Campus approved all procedures (protocol 24-0259.11), which followed the NIH *Guide for the Care and Use of Laboratory Animals*.

We studied seven adult C57BL/6J mice from The Jackson Laboratory. Three males carried functional Neuropixels 2.0 probes for neural recordings. A separate cohort of two males and two females, with non-functional implants (broken or dummy probes), was used to study how mice adapted to carrying different loads. Mice were 4–16 months old during testing and weighed 23.7–39.3 g over the course of the experiments.

Mice were housed in groups with implanted and nonimplanted cagemates. A divider separated them after surgery, and they were reunited after recovery. The cages measured approximately 27 *×* 48 *×* 20 cm (width *×* length *×* height) and contained Alpha-Dri bedding, nesting material and enrichment. The room was kept at 20–22.2 *^◦^*C with a humidity set point of 45%. Testing took place during the dark phase of a reversed light cycle (lights on 21:00–09:00). Food was restricted to keep each mouse at 85% or more of its pre-restriction body weight. Hydrogel or water was freely available.

#### Surgery

The three mice receiving functional probes were anesthetized with isoflurane (2.5–3% for induction and 1.75–2% for maintenance) and placed in a stereotaxic frame. Before incision, mice received buprenorphine (0.1 mg kg*^−^*^1^), a subcutaneous line block of bupivacaine (*≤*8 mg kg*^−^*^1^) and warmed sterile saline (0.5 ml subcutaneously).

We targeted dorsal CA1 in the right hemisphere with four-shank Neuropixels 2.0 probes (*−*1.98 mm anteroposterior and +1.40 mm mediolateral relative to bregma). Each probe was mounted in a recoverable fixture and lowered vertically to a depth of 3.5 mm. The craniotomy was sealed with silicone elastomer (DOWSIL 3-4680, Dow Chemical), the probe was supported with dental cement or composite (Absolute Dentin, Parkell), and the assembly was secured to the Metabond-coated skull with acrylic resin (DuraLay, Reliance Dental). A headbar was cemented posterior to lambda. A skull screw over the left frontal cortex served as ground. We checked probe function with a brief recording on the day of surgery.

Mice in the mock cohort underwent a similar surgical procedure, in which Neuropixels 2.0 probes with broken shanks were cemented to the skull at the same stereotaxic coordinates. No craniotomy was performed, and the probes did not penetrate the brain.

Mice received ketoprofen (5 mg kg*^−^*^1^ subcutaneously) on recovery and once daily for the next 2 days. Behavior was monitored, and the incision was checked for signs of irritation or infection, for at least 2 days. Experimental recordings began on or after postoperative day 3.

#### Handling

The mice had already been handled for at least 5 days as part of another study. We handled them for up to 15 min a day on 2 additional days before surgery. We picked them up in a tunnel or in cupped hands [37, 38] and scored their approach, signs of stress, ease of handling and willingness to accept a treat.

#### Learning to wear the backpack

After recovery, we introduced mice first to head fixation, then to the strap and finally to the backpack. Each stage began on an air-supported ball with the mouse head-fixed. Each mouse’s behavior set the pace. The load was increased before the time the mouse wore it was extended. If a mouse walked on its toes, hunched, leaned to one side or had trouble eating or rearing, we adjusted the fit or reduced the load. Mice in the mock cohort became comfortable carrying 5 g and subsequently 9 g backpacks within two to three sessions at each load. Experimental sessions in the arena continued over a period of 4–6 weeks. Body weight, load, wear time and behavior were recorded at each session.

#### Fitting

With the mouse awake and head-fixed, we removed the protective casing and screwed the JETPAK link to the headbar, through the hole in the headframe. We then tied the tourniquet strap around the upper torso by pulling it taut through the holes in the 3D printed housing, and then knotted the strap twice to ensure that it could not slip. The probe was then connected to the board, the connection was covered with a protective tube, and the two cells were folded down along the mouse’s sides like saddlebags. After the session, we disconnected the probe, removed the backpack and replaced the casing.

#### Load limits and welfare criteria

We weighed each mouse before every training and recording session. The protocol limited the combined weight of the harness and electronics worn on the torso to 10 g. Mice with functional probes wore a 5 g mock backpack before progressing to JETPAK (7.2 g). Mice in the mock cohort were filmed without a backpack and while carrying 5 g and 9 g mock backpacks. Our protocol specified immediate backpack removal for difficulty breathing, inability or unwillingness to move, dragging of the limbs or abdomen, or repeated vocalization. It also specified removal if scratching or chewing at the harness, shaking, toe walking, grimacing, a low gait or failure to rear persisted for 10 min. No session was ever terminated on the basis of these criteria.

### 4.4 Behavior

#### Tunnels arena and stereo pose tracking

Mice explored a hexagonal arena measuring 109 cm diagonally. The arena had four open tunnels, each 5.7 cm wide. Two 56 cm tunnels were stacked above one another and the other two were 25 cm long. A staircase led to the first level. We placed foraging bites in the arena to encourage exploration. Sessions lasted 10–45 min.

A stereo pair of infrared cameras (FLIR Blackfly S BFS-U3-63S4M-C) filmed the mice at 50 frames per second, with each frame triggered by the PolySync clock. We acquired video with polyvidcam, our custom software for multi-camera recording, which we also used to annotate 10 keypoints per pose (including the nose, the rump and the base of the tail) on a subset of frames. With these labels we trained a YOLO26 pose-estimation model (medium size, YOLO26m) [39] to detect the keypoints in each camera view. The cameras were calibrated from reference points at known positions in the arena, marked in the image from each camera. Keypoints were then triangulated across the two cameras to obtain their positions in three dimensions.

#### Behavior classification

Behavior was classified from the tracked position of the rump and from the IMU on the backpack, which were synchronized with each other. The mouse was considered stationary when the rump stayed within 0.2 cm of its mean horizontal position in a 2 s window, measured as a root-mean-square distance, with windows advanced in steps of 0.5 s. Climbing was identified as a transition of the rump between two stable heights. All remaining time was classified as moving. For comparisons of walking with turning, the two were separated using the yaw rate from the IMU, averaged over 100 ms. A turn began when the yaw rate stayed at or above 90 *^◦^* s*^−^*^1^ in one direction for at least 100 ms, and ended when it stayed below 45 *^◦^* s*^−^*^1^ for 100 ms. A reversal in direction restarted the detection. Movement outside of turns was labeled walking.

#### Movement measures

For each session we used the rump trajectory, classified into stationary, moving and climbing periods as described above. Time moving is the percentage of all classified time that fell in moving periods. Speed when moving is the forward difference of the rump keypoint over those periods, smoothed with a Gaussian kernel (*σ* = 0.5 s). Tortuosity describes how winding a path is. It was computed as the horizontal length of the path divided by the straight-line distance between its start and end, in 2 s windows spaced 0.5 s apart that lay entirely inside moving periods. Windows with no net displacement were excluded.

#### Playground tracking

Mice in the mock cohort also explored a playground with a running wheel, a mesh tower and other objects for up to 1 hour. The playground was filmed with a different color camera (recorded at *≈*30 frames per second, analyzed at 15 frames per second). A background image was computed as the per-pixel median of the first frames, before the mice entered the arena. Each mouse was detected as a dark region that differed from this background in OpenCV [40], the center of a mouse was taken as the centroid of this region, and positions were smoothed with a Gaussian kernel (*σ ≈* 0.1 s), after interpolating gaps shorter than *≈*0.5 s. To follow two mice at once, detections were assigned to tracks by minimizing the total displacement from the previous frame, solved as a linear assignment problem [41]. The tracks therefore follow continuity of position and are not tied to a particular mouse. They can swap when the mice are close together or one is hidden from view, which does not affect the measures reported here. Objects were outlined manually in the image. A visit to an object was a period of at least 0.5 s in which the center of the mouse was inside the outline of the object or within 4 cm of it. The durations of visits were summed to obtain the time spent at each object. The mouse was assigned to the acrylic forest whenever its center lay within the footprint of the forest, which took precedence over other objects. When tracking was lost for at least 1 s and the last tracked position before the loss was outside the forest and within 6 cm of an object, the period was classified separately as putative hiding in the nearest such object.

### 4.5 Neural data processing and validation

#### Spike sorting

Extracellular recordings were processed using a custom adaptation of the Allen Institute for Brain Science’s extracellular electrophysiology pipeline for SpikeGLX data (https://github.com/jenniferColonell/ecephys_spike_sorting). We first converted JETPAK recordings to SpikeGLX format using NP2SGLX. Action-potential signals were then preprocessed with CatGT using a 12th-order Butterworth band-pass filter (300–10,000 Hz), global common-average referencing, and transient-artifact correction. We detected and clustered spikes using Kilosort4 [42], followed by duplicate-spike removal, mean-waveform extraction using C_Waves, and calculation of waveform and spike-train quality metrics. Local-field-potential signals were generated separately using a 500-Hz low-pass filter without an additional high-pass filter, yielding a sampling rate of approximately 2.5 kHz.

#### Comparison with tethered recordings

We recorded from the three males with functional probes. Each comparison began and ended with a 10-min tethered recording while the mouse was head-fixed on the ball. In between, the mouse explored the arena for 30 min while JETPAK recorded from the same sites, about 96 per shank near the cell layer. The skull screw was the sole ground for JETPAK. To compare recordings of equal duration, the two tethered recordings were sorted together with a 10-min segment of the intervening JETPAK recording. Noise *in vivo* was estimated on low-activity channels, defined as those with event rates below 0.01 Hz, as 1.4826 times the median absolute deviation of the spike-band signal. Noise and unit yield were compared between tethered and JETPAK recordings made on the same day (Fig. 4g,h), counting units that met the criteria described next.

#### Unit criteria

Good units were counted using criteria adapted from the International Brain Laboratory’s Recording Inclusion Guidelines for Optimizing Reproducibility (RIGOR) [25]. Clusters were retained if they passed the sliding refractory-period contamination test (slidingRP = 1) and the non-Gaussian amplitude-distribution cutoff test (nongauss_noise_cutoff = 1), and had a peak-to-peak mean waveform amplitude greater than 50 *µ*V. The amplitude criterion used the peak-to-peak mean waveform amplitude in place of the median spike amplitude specified by RIGOR.

### 4.6 Hippocampal recording and analysis

#### Recording site and sessions

The stereotaxic target, insertion depth, theta-band local field potentials (LFPs) and spatial firing patterns were consistent with CA1. As we did not verify probe locations histologically, we refer to the region as putative CA1. To relate firing to the position of the mouse as it explored, JETPAK recorded alone in separate 30-min or 45-min sessions, which were synchronized with video (Section 4.1).

#### Local field potentials

Faulty channels and windows in which the signal saturated were left out of these analyses. Ripple-band power was the power spectral density integrated from 150 to 250 Hz, computed in 1 s windows from stationary periods in the behavior, and averaged across windows for each recording site. In each recording, theta was measured on the channel with the strongest 5–10 Hz peak. Theta prominence measures how strongly rhythmic activity in the theta range (5–10 Hz) stands out above background brain activity. For each behavioral bout of at least 0.5 s, a Welch spectrum was computed and its aperiodic background was estimated with irregular-resampling auto-spectral analysis (IRASA) [43]. Theta prominence is the largest value of 10 log_10_(*P/P*_background_) between 5 and 10 Hz.

#### Place cell selection

We quality-screened units using Bombcell [44], with additional exclusion of non-somatic waveforms (trough-to-peak duration *<*0.25 ms or half-maximal amplitude on fewer than three channels). Firing-rate maps were constructed by dividing separately Gaussian-smoothed spike-count and occupancy maps (*σ* = 5 cm), including only when the mouse’s speed was *≥*4 cm s*^−^*^1^ and excluding low occupancy bins. Binning respected the tunnel boundaries, smoothing did not allow propagation of information across tunnel walls, and different floors of the arena were treated separately. We then calculated spatial information in bits per spike following Skaggs et al. [45]. Significance was assessed using 2,000 circular shifts of spike times relative to position, excluding shifts within 20 s of zero, following the approach of Duvelle et al. [46]. Units were classified as putative place cells when shuffle probabilities passed Benjamini–Hochberg correction across tested units within each recording at a false discovery rate of 0.05.

#### Candidate sleep

We identified candidate NREM sleep from the aperiodic exponent of the LFP, which measures how steeply the background spectrum falls with frequency. The exponent was the negative slope of the IRASA background [43] between 4 and 90 Hz on logarithmic axes, computed in 2 s windows every 1 s and averaged over 15 s. It was expressed as a robust *z* score relative to periods when the mouse was mostly moving, using their median and 1.4826 times their median absolute deviation. A candidate period began when *z* rose above 4.5, ended when it fell below 4.0, and was kept if it lasted longer than 6 s. Muscle activity was estimated separately and played no part in selecting candidates. Four widely spaced probe channels were band-pass filtered at 300–600 Hz without referencing and averaged, and the root-mean-square amplitude was taken in 4 s windows every 1 s.

### 4.7 Use of AI tools

AI coding assistants (Claude, ChatGPT, various models) were used throughout the development of the firmware, the PolySync and NP2SGLX software, and the analysis code. The authors reviewed and tested all code and take full responsibility for the content of this work.

## Data availability

The data that support the findings of this study will be made available upon publication.

## Code and hardware availability

Circuit diagrams of the electronics and battery boards are provided in Extended Data Figs. 2 and 3. Board design files, a parts list, CAD files for the 3D-printed parts, firmware, the PolySync and NP2SGLX software, assembly guides and behavioral protocols will be released at https://koaylab.org/jetpak upon publication.

## Acknowledgements.

The development of JETPAK was made all the more enjoyable by the creativity, enthusiasm and willingness of our colleagues to experiment alongside us. We thank E. Solomon for hand-sewing our early backpacks; J. Talbot for bringing our early backpack ideas to life and exploring lightweight yet durable 3D-printing materials; and S. Goetsch for designing cage dividers that facilitated post-operative recovery and successful reunification of cagemates. We thank T. Hay for her patience and enthusiasm in handling, head-fixing and weight-training mice, as well as conducting mock-implant experiments. We are grateful to A. Cheng for sharing her SCREWx implant design, generously guiding us through its adaptation to our surgical procedures and performing surgeries; S. Lindo for performing both functional Neuropixels and mock-implant surgeries and helping refine and test the protective implant casing; and A. Gracias and C. Morrow for performing functional and mock implantations, respectively. We thank T. Harris for sharing our excitement and encouraging us to pursue this new direction for the field. We also thank the members of the Teensy Forum for generously sharing their expertise and helping us resolve coding challenges. We are grateful to everyone who shared in the many iterations and small victories that made developing JETPAK such a rewarding experience. This research was supported by the Technology and Open Science Fund of the Janelia Research Campus and by the Howard Hughes Medical Institute.

## Author contributions

S.A.K. conceived the project. S.W. led the project and its technical program, coordinating the engineering, surgical and animal teams from first prototype to validated device. S.W. also led the research and development needed to make the backpack work on mice, including its fit, the acclimation protocol and group housing with implants, with input from R.G., and performed the animal experiments. S.S. led the engineering of *\*jetpak{ and advised on all aspects of its design. S.S. designed the system architecture and the electronics and battery boards, wrote the FPGA logic and the firmware, and validated the device on the bench. S.J. did the mechanical design and wrote prototype software that contributed to PolySync. A.G. assembled all circuit boards and contributed to design refinements. B.A. wrote NP2SGLX and consulted on the firmware. R.G. tested successive backpack prototypes and assessed animal behavior and welfare. J.C. advised on the project throughout, including Neuropixels integration, the electrophysiology pipeline and its validation, and performed and analyzed the noise tests in saline. P.Y. ran the spike-sorting pipeline, and analyzed noise and unit yield *\*textit*{*in vivo*}* and the behavior of mice in the playground. A.W. sponsored the engineering effort and managed project resources. S.A.K. directed the research, wrote the PolySync framework, analyzed hippocampal activity and behavior in the tunnel arena, and took part in troubleshooting throughout development. S.A.K. and S.W. wrote the manuscript, with major edits from J.C., S.S., R.G., and P.Y. All authors reviewed and approved the manuscript.

---

**Extended Data Fig. 1.**
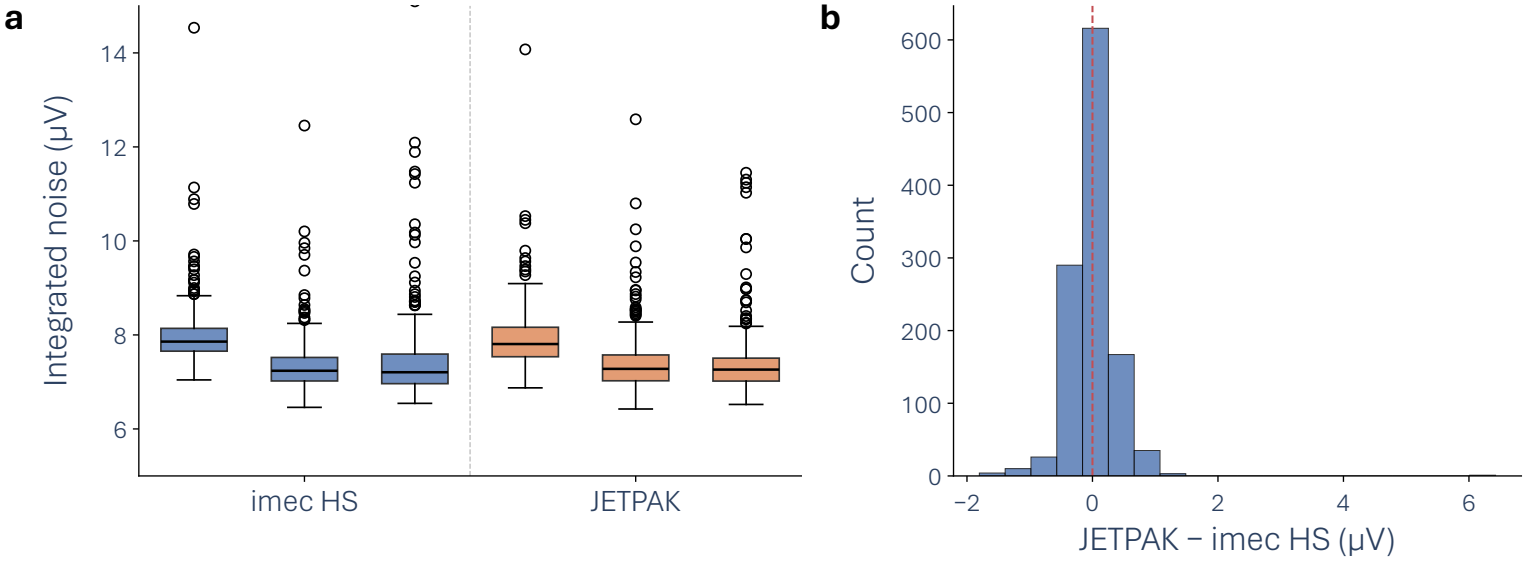
Noise in saline with a standard imec system and with untethered JETPAK. a, Distribution of noise across channels for each of three probes, recorded with each system. The spread within a probe reflects variation between the amplifiers of individual channels. **b,** Differences in noise between the two systems for each channel, pooled across the three probes. Two one-sided tests (TOST) with 95% one-sided confidence (90% two-sided confidence interval) show that the mean difference is no larger than 0.02 *µ*V.

**Extended Data Fig. 2.**
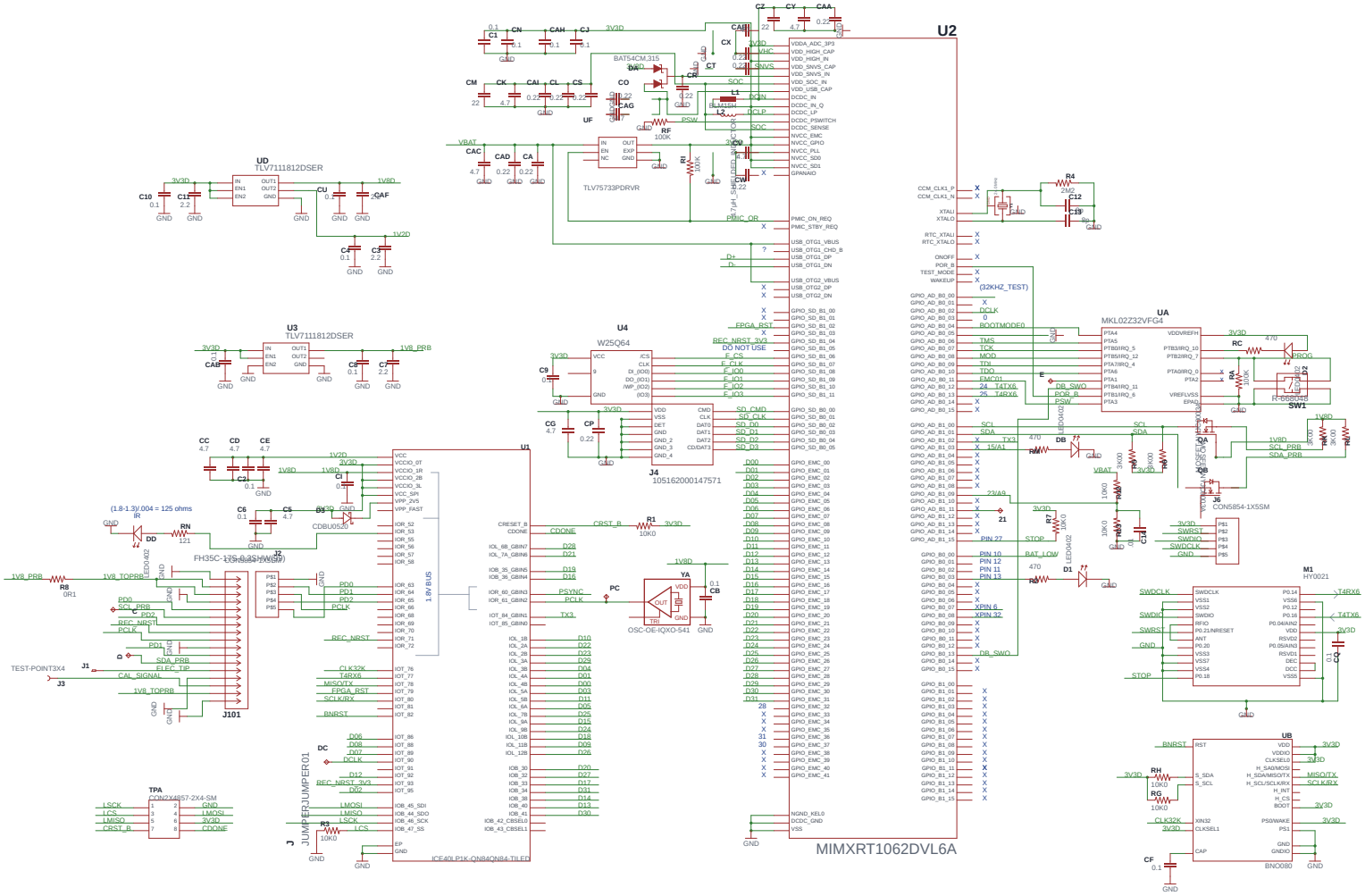
**Circuit diagram of the electronics board.**

**Extended Data Fig. 3.**
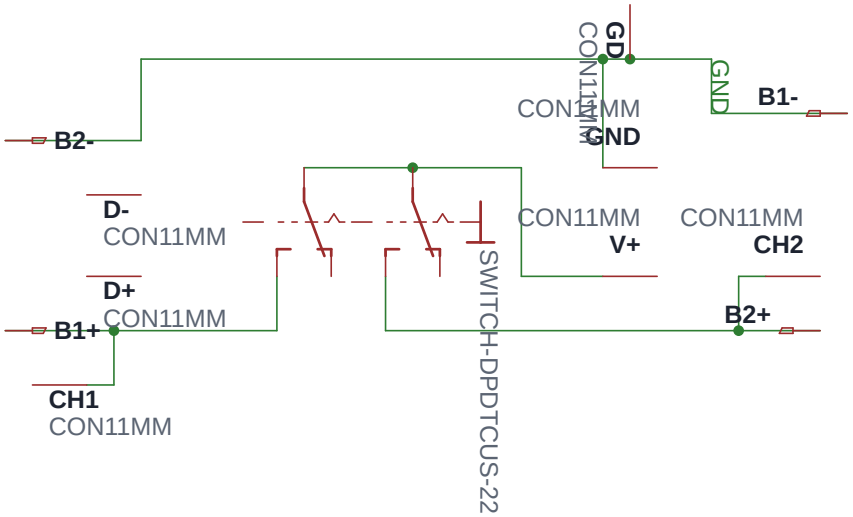
**Circuit diagram of the board that connects the two cells to the electronics board.**

